# A toolkit for sheep B cell identification, immunoglobulin amplification and recombinant antibody expression

**DOI:** 10.64898/2026.12.01.770567

**Authors:** Kathleen V. Humphreys, Theocharis Tsoleridis, Bharti Mittal, John C. Schwartz, Lucia Gaetani, Kathryn Waller, Yolanda Corripio-Miyar, Antonella Schiavone, Tom N. McNeilly, Danish Munir, Kerry Newbrook, Christine Rollier, John A. Hammond, Marie Bonnet-Di Placido

## Abstract

Antibody responses in sheep can be measured in serum, but it remains difficult to identify the B cells behind those responses and recover the heavy and light chains they express together. We developed a workflow to identify sheep B cells in blood, recover their immunoglobulin sequences and express selected antibodies. In cryopreserved peripheral blood mononuclear cells, antibodies against CD40, immunoglobulin light chain, CD79α and Pax5 stained broadly overlapping populations by flow cytometry analysis. Excluding dead cells, T cells and monocytes increased the proportion of CD79α⁺Pax5⁺ cells within the CD40⁺ gate, providing a surface-sorting strategy for B cell enrichment. To recover immunoglobulin sequences from these cells, we designed sheep-specific heavy-, λ- and κ-chain primers and assessed their coverage using published repertoire data and in-house 5′ RACE sequences. We then validated the primers using sheep PBMC cDNA, confirming amplification of the main expressed gene groups both individually and following multiplex PCR. Primers were further applied to sorted single cells and detected heavy- and light-chain PCR products in approximately one-third of wells. Three selected antibody constructs were cloned and gave detectable recombinant expression. To assess the approach at higher throughput, we adapted a 10x Genomics workflow for sheep. Initial sequencing recovered one heavy and one light chain from approximately 15% of estimated cells; separate heavy-chain re-amplification and resequencing increased this to approximately 65%. Together, these methods provide a route from identifying a sheep B cell to recovering its naturally paired immunoglobulin chains and expressing its antibody. With antigen-probe sorting, this workflow could be used to isolate cells induced by infection or vaccination and further test the binding and function of the antibodies they produce.

## 1. Introduction

Antigen-specific antibody titres provide a measure of the humoral response to infection or vaccination, but do not show which B cells produced those antibodies. An antibody’s binding site depends on both its heavy- and light-chain variable regions, so recovering the two chains from the same cell preserves their natural pairing. The value of this approach was shown in cattle, where antibodies isolated from individual B cells revealed a cross-serotype neutralising epitope of foot-and-mouth disease virus[1]. In sheep, early antigen-specific IgG1 responses after paratuberculosis vaccination were associated with subsequent protection[2], while blood transcriptional responses after foot-and-mouth disease vaccination were associated with antibody levels[3]. Antibodies also appear central to protection induced by vaccines targeting hidden gut antigens of *Haemonchus contortus[4]*. Identifying the B cells contributing to these responses, and expressing their antibodies, would allow individual antibody specificities and functions to be examined.

Sheep have served as a large-animal model in fundamental immunology. In particular, studies of the ileal Peyer’s patch have provided insights into B cell development and diversification of the antibody repertoire[5]. Antibodies against sheep immunoglobulin isotypes have been used to follow changes in B cells after antigen exposure, and staining for the B cell transcription factor Pax5 has been demonstrated in sheep lymph-node tissue[6, 7]. To build on these studies, antibody combinations are needed to identify sheep B cells in blood and select them for paired antibody sequencing.

More recently, knowledge of sheep immunoglobulin genes has greatly improved. The light-chain loci have been characterised, the heavy- and light-chain loci have been annotated in a recent genome assembly, and sequencing has described the expressed heavy-, κ- and λ-chain repertoires of sheep[8–10]. These resources provide a basis for designing sheep immunoglobulin primers and assessing how well they cover expressed sequences. Sheep antibody variable regions have previously been amplified and used to produce antigen-binding single-chain antibody fragments[11]. Recovering a natural heavy-light chain pair means obtaining both chain sequences from the same B cell, which cannot be established from bulk repertoire sequencing.

In cattle, flow cytometry panels have been developed to examine putative B cell subsets, including with transcription factor antibodies originally developed for other species[12, 13]. Methods for recovering paired antibody sequences are also available[14]. A comparable workflow for sheep requires B cell staining reagents and immunoglobulin primers to be assessed specifically for this species.

In this study, we developed an antibody panel to identify sheep B cells by flow cytometry and gating strategies for their isolation. We designed sheep immunoglobulin primers, assessed their coverage against published and in-house 5′ RACE data, and tested amplification from PBMC cDNA and individually sorted cells. We also adapted a cattle 10x Genomics Chromium workflow for sheep and cloned and expressed a small number of recovered heavy-light chain pairs. Fig 1 summarises the workflow, from B cell identification to antibody sequencing and recombinant expression.

**Fig 1.**
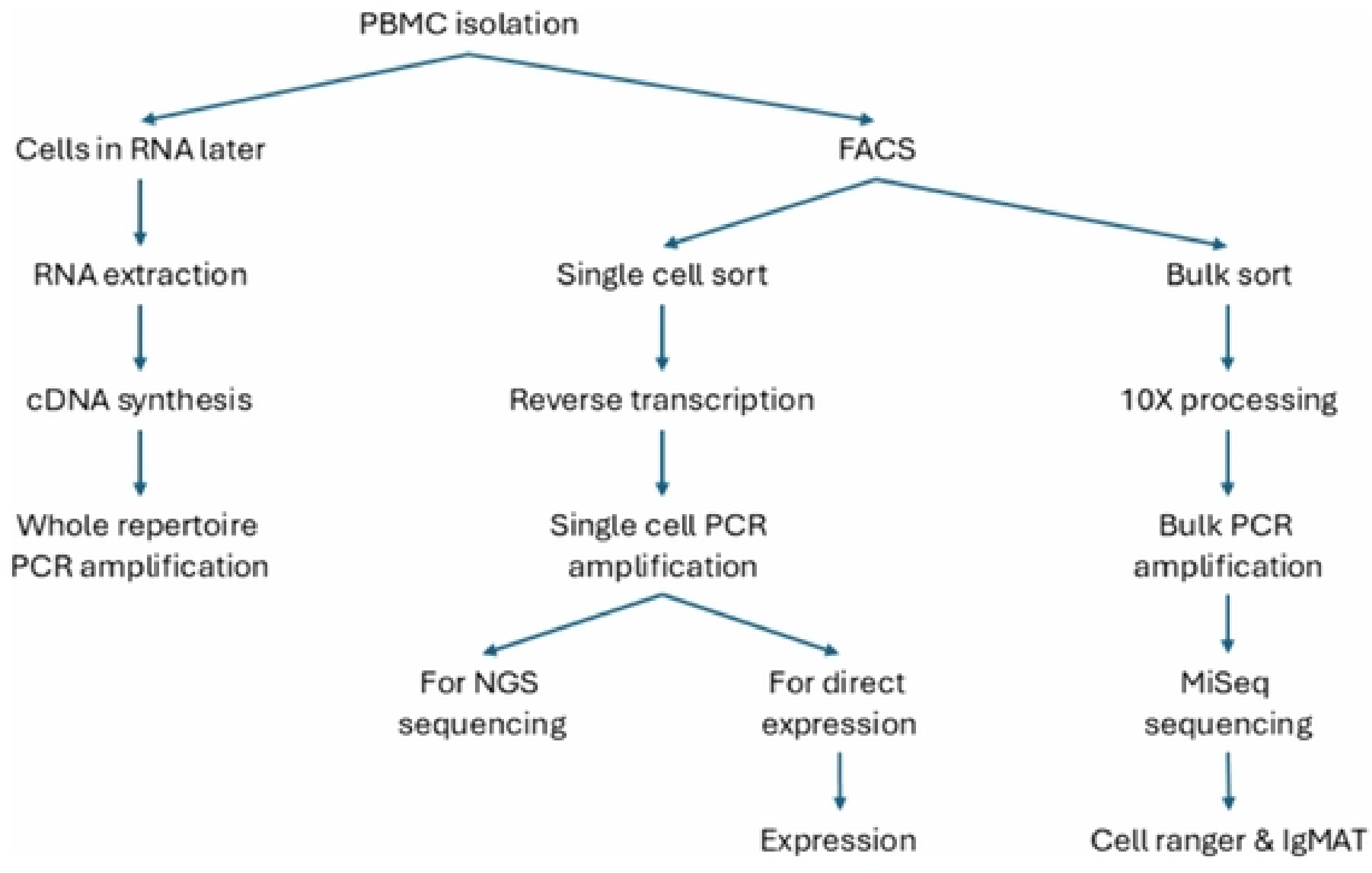
Workflow for ovine immunoglobulin repertoire analysis and recombinant antibody expression. Following PBMC isolation, cells were either preserved in RNAlater (Invitrogen, 10427114) for RNA extraction, cDNA synthesis and whole-repertoire PCR, or stained for fluorescence-activated cell sorting (FACS). Individually sorted cells underwent reverse transcription and PCR amplification for next-generation sequencing or direct cloning and antibody expression. Bulk-sorted cells were processed using the 10x Chromium workflow, followed by PCR amplification, MiSeq sequencing and analysis with Cell Ranger and IgMAT.

## 2. Material and methods

### 2.1. Sheep blood collection and PBMCs preparation

Antibody titrations and flow cytometry panel optimisation were performed using cryopreserved PBMC isolated from the blood of 13 Scottish Mule sheep (12 females, aged 3 to 7 years old, one 1-year old male), housed at the Moredun Research Institute (UK). Additional heparinised blood was collected from 4 control sheep (cross-breed, 1 female and 3 males, aged 4 years old) housed at the Animal and Plant Health Agency (APHA; Addlestone, UK). PBMC were isolated from this blood and cryopreserved as described below.

Heparinised blood was diluted 1:2 in phosphate-buffered saline (PBS) and layered over Histopaque 1083 (Sigma-Aldrich; 10831-100ML). Following centrifugation at 1,200 × *g,* 22°C for 30 min, PBMC were collected from the interface and washed in cold PBS by spinning at 500 x g, 4°C for 10 min. Residual erythrocytes were removed by incubation in red blood cell lysis buffer (Biolegend; 420302) for 5 mins. Cells were washed again and counted; wash centrifugations were performed at 400 × *g* for 10 min. PBMC were resuspended at 2 × 10⁷ cells/mL in horse serum (Sigma Aldrich; H1138-500ML) heat inactivated at 56°C for 30 minutes, containing 10% (v/v) dimethyl sulfoxide and stored overnight at −80°C then in liquid nitrogen prior to use.

### 2.2. Antibody selection and panel design

Antibodies with potential to identify or characterise sheep B cells were selected from the literature and obtained commercially or through collaborators (S1 Table). They were tested for binding on cryopreserved sheep PBMC, and antibodies giving a discernible positive population and useful separation from T cells and monocytes were taken forward. Three panels were assembled from these selected antibodies (Table 1).

**Table 1:**
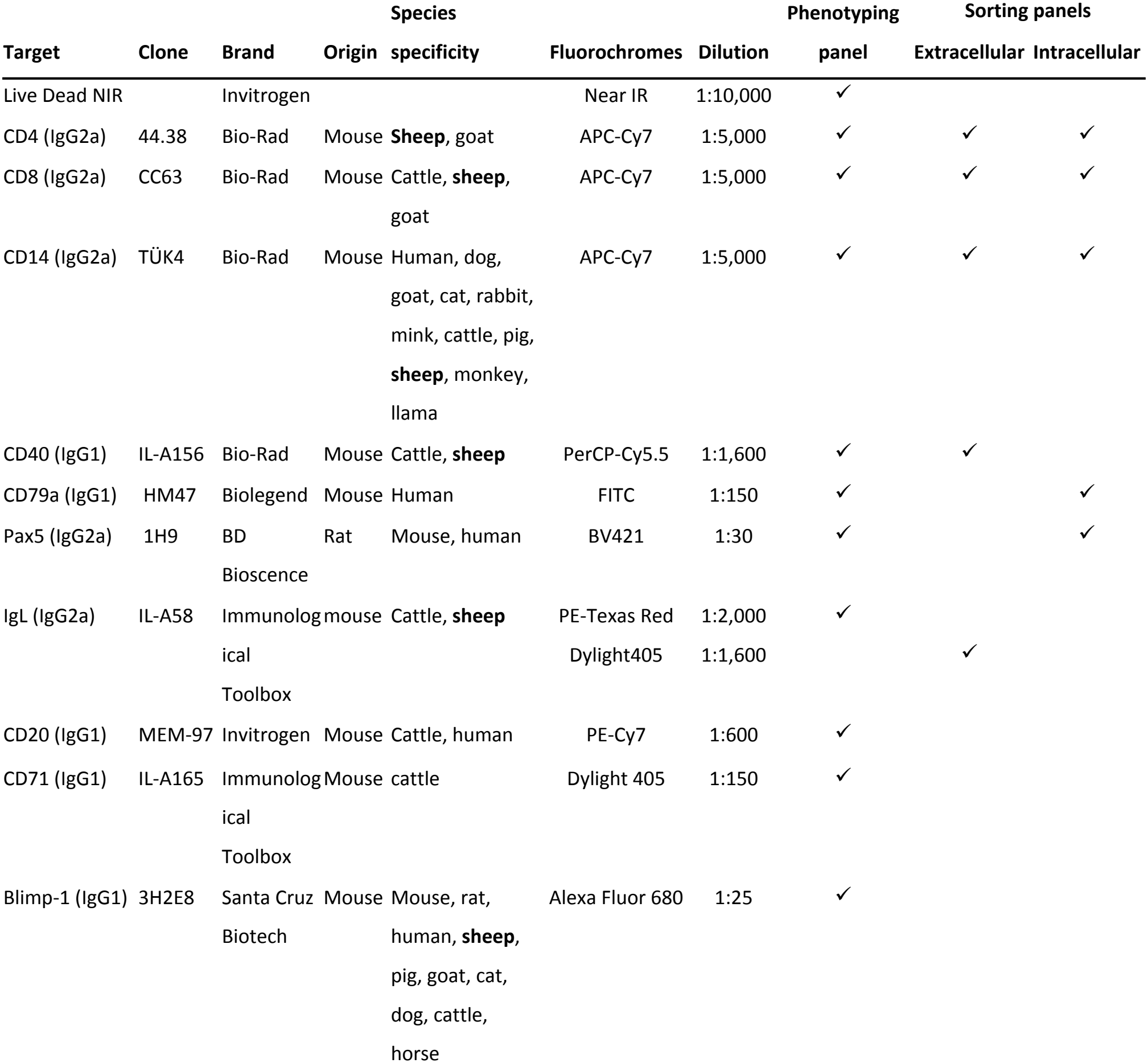
Monoclonal antibodies and viability dye used in the sheep B cell phenotyping and sorting panels.

| **Target** | **Clone** | **Brand** | **Origin** | **Species specificity** | **Fluorochromes** | **Dilution** | **Phenotyping panel** | **Sorting panels** |  |
|  |  |  |  |  |  |  |  | **Extracellular** | **Intracellular** |
|---|---|---|---|---|---|---|---|---|---|
| Live Dead NIR |  | Invitrogen |  |  | Near IR | 1:10,000 | ✓ |  |  |
| CD4 (IgG2a) | 44.38 | Bio-Rad | Mouse | **Sheep**, goat | APC-Cy7 | 1:5,000 | ✓ | ✓ | ✓ |
| CD8 (IgG2a) | CC63 | Bio-Rad | Mouse | Cattle, **sheep**, goat | APC-Cy7 | 1:5,000 | ✓ | ✓ | ✓ |
| CD14 (IgG2a) | TÜK4 | Bio-Rad | Mouse | Human, dog, goat, cat, rabbit, mink, cattle, pig, **sheep**, monkey, llama | APC-Cy7 | 1:5,000 | ✓ | ✓ | ✓ |
| CD40 (IgG1) | IL-A156 | Bio-Rad | Mouse | Cattle, **sheep** | PerCP-Cy5.5 | 1:1,600 | ✓ | ✓ |  |
| CD79a (IgG1) | HM47 | Biolegend | Mouse | Human | FITC | 1:150 | ✓ |  | ✓ |
| Pax5 (IgG2a) | 1H9 | BD Bioscence | Rat | Mouse, human | BV421 | 1:30 | ✓ |  | ✓ |
| IgL (IgG2a) | IL-A58 | Immunological Toolbox | mouse | Cattle, **sheep** | PE-Texas Red<br>Dylight405 | 1:2,000<br>1:1,600 | ✓ | ✓ |  |
| CD20 (IgG1) | MEM-97 | Invitrogen | Mouse | Cattle, human | PE-Cy7 | 1:600 | ✓ |  |  |
| CD71 (IgG1) | IL-A165 | Immunological Toolbox | Mouse | cattle | Dylight 405 | 1:150 | ✓ |  |  |
| Blimp-1 (IgG1) | 3H2E8 | Santa Cruz Biotech | Mouse | Mouse, rat, human, **sheep**, pig, goat, cat, dog, cattle, horse | Alexa Fluor 680 | 1:25 | ✓ |  |  |

The B cell phenotyping panel contained antibodies against CD20, CD40, CD71, CD79α, immunoglobulin light chain (IgL), Pax5 and Blimp-1, together with CD4, CD8 and CD14 for exclusion of T cells and monocytes, and a viability dye. This panel was designed to examine the distribution of B cell phenotypes within sheep PBMC, while two smaller panels were designed for fluorescence-activated cell sorting (FACS). The extracellular panel identified putative B cells using CD40 and IgL, whereas the intracellular panel used CD79α and Pax5. Both panels included antibodies against CD4, CD8 and CD14 for exclusion of other non-B cell populations. The relationship between the CD40⁺ and CD79α⁺Pax5⁺ populations were assessed by overlaying the populations.

### 2.3. PBMC staining and spectral flow cytometry

Cryopreserved sheep PBMC (sheep 1 and 2 were Scottish mules from Moredun and sheep 3 was a crossbreed from APHA) were thawed into 10 mL of pre-warmed complete RPMI 1640 medium (Gibco; 11875093) and centrifuged at 450 × *g* for 10 min at 4 °C (wash spin conditions for unfixed cells, 5 minutes once transferred to plate). The cells were resuspended in PBS containing 10% (v/v) heat-inactivated horse serum (HI-HS, blocking buffer), counted, and adjusted to 1 × 10⁷ cells/mL in staining buffer consisting of PBS, 0.5% (v/v) HI-HS, 2 mM EDTA and 0.01% (v/v) sodium azide. One million cells were dispensed into each well of a V-bottom 96-well plate (Nunc; 10144473) for staining.

For the phenotyping panel, the PBMC were first incubated with anti-IgL antibody (IL-A58) and LIVE/DEAD Fixable Near-IR stain (Invitrogen; L34976) for 1 h at 4°C. Following a wash in staining buffer, antibodies against CD4, CD8, CD14, CD20, CD40 and CD71 were diluted in staining buffer and added at optimised dilutions for 1 h at 4°C. Details of antibody clones, fluorochromes and working dilutions are given in Table 1. Cells were washed in staining buffer and then PBS before fixation and permeabilisation using the Foxp3/Transcription Factor Staining Buffer Set (eBioscience; 00-5523-00), according to the manufacturer’s instructions. Antibodies against CD79α, Pax5 and Blimp-1 were added and incubated in permeabilisation buffer for 30 min at 22°C. Centrifugation after fixation was performed at 600 × *g* for 5 min to reduce cell loss. Cells were resuspended in PBS containing 1 mM EDTA ready for acquisition.

Samples were acquired on a five-laser Cytek Aurora spectral flow cytometer on the same day of staining, equipped with 355, 405, 488, 561 and 640 nm lasers and 64 fluorescence detection channels. Single-colour controls were used as spectral references, and autofluorescence was included during spectral unmixing in SpectroFlo (Cytek Biosciences). Between 1 × 10⁵ and 3 × 10⁵ lymphocyte events were acquired for staining references. For the fully stained samples used in the t-SNE analysis, approximately 5 × 10⁵ events were acquired per sample.

### 2.4. Flow cytometry analysis

Data were analysed using the tSNE function in FlowJo version 10.10.0 with the FlowSOM (version 4.1.0). Lymphocytes were selected by forward and side scatter, followed by singlet gates based on FSC area versus height and SSC area versus height. Two technical replicates from each sheep were concatenated before analysis; animals were analysed separately. Dead cells and cells positive for CD4, CD8 or CD14 were excluded using the combined dump gate. The full gating sequence is shown in Fig S1A.

To assess the effect of dump exclusion, the CD40⁺ gate was examined first among live singlets and then among live, dump-negative singlets. The proportions of CD79α⁺Pax5⁺ cells within the CD40⁺ gate were compared between these two populations. We also examined CD79α and Pax5 staining in the CD40⁻ gate (Fig S2A), and assessed the overlap of CD4⁺, CD8⁺ and CD14⁺ cells with the CD40⁺ gate (Fig S2B).

### 2.5. Cell sorting for single-cell V(D)J amplification

To assess single-cell V(D)J amplification, we used one plate of cells sorted during a separate study. Cryopreserved PBMCs were obtained from the 1-year-old Scottish Mule sheep male, that had previously received three vaccinations with *Haemonchus contortus* H-gal-GP [15] formulated with 1 mg Quil A adjuvant (Croda Pharma, Snaith, UK). PBMCs were labelled with the extracellular sorting panel (Table 1), followed by identification of antigen-specific B cells using fluorochrome-labelled antigen probes (H-gal-GP-PE and H-gal-GP-APC). Live, dump-negative CD40⁺ cells positive for the probe were index sorted on a BD FACSAria (BD Biosciences) into a 96-well PCR plate (FrameStar; 4ti-1200/C). Each well contained 10 µL of RNase-free collection buffer comprising 10 mM Tris (pH 8.0) and 1 U/µL RNasin® Plus RNAse Inhibitor (Promega; N2615). A row of empty wells was reserved as for controls. IgL was included in the panel so that its fluorescence intensity could be compared between cells with and without successful PCR amplification using the index-sorting records. This plate was analysed here for immunoglobulin-chains recovery; the specificity of the recovered antibodies for the sorting antigen was not assessed.

For the high-throughput single-cell workflow, 250,000 CD40⁺ cells from a 3-year-old Scottish Mule were sorted using the extracellular sorting panel (Table 1) into a 15mL falcon tube coated and containing RPMI 1640 medium (Gibco; 11875093) for subsequent processing on the 10x Genomics Chromium platform. The plate-based and Chromium datasets presented here were generated from different sheep.

### 2.6. Design of sheep immunoglobulin primers

The constant region genes at the IGH (chromosome 18: 69,327,000-69,690,000), IGL (chromosome 17: 70,455,000-70,950,000) and IGK (chromosome 3: 59,595,000-59,755,000) loci were manually annotated in the White Dorper sheep genome assembly (Oar_ARS-UKY_WhiteDorper_v1.0; GCA_022244695.1), the most contiguous sheep assembly at the time of analysis, using Artemis (release 18.2.0)[16]. BLASTN [17] and curated San Clemente goat sequences [18] were used to support the annotation. Reverse primers were designed in conserved regions of the first constant region domain, using sheep and goat orthologues. Primer3web (version 4.1.0; default settings) was used to assist primer selection[19]. Candidate binding sites were then checked against available long-read genome assemblies from East Friesian (NWAFU_Friesian_1.0; GCA_018804185.1), Romanov (Oar_ARS-UKY_Romanov_v1.0; GCA_022244705.1) and Rambouillet sheep (ARS-UI_Ramb_v3.0; GCA_016772045.2).

Forward primers for repertoire sequencing were designed in conserved regions of variable gene exon 1. Curated sheep and goat sequences from IMGT [20] were aligned using Clustal Omega version 1.2.3 with default settings[21]. A separate set of forward primers was designed for direct sequencing, beginning at the first codon of framework region 1 to preserve the reading frame. The start of framework region 1 was inferred from the predicted leader peptide cleavage site using SignalP version 6.0[22].

### 2.7. In silico assessment of primer coverage using a published 5′ RACE dataset

Primer coverage was first assessed using publicly available 5′ rapid amplification of cDNA ends (RACE) immunoglobulin repertoire data from four Suffolk-cross sheep maintained under routine vaccination schedules aged 1.5 to 6 years old[10]; BioProject PRJNA900592. Paired-end 300 bp FASTQ files for the heavy, κ and λ chains were downloaded using the SRA Toolkit (3.0.1 / 2.8.0). Read quality and adapter content were examined with FastQC version 0.12.1[23], and reads were trimmed with Trim Galore v0.6.10[24]. Paired reads were merged with FLASH version 1.2.11[25], and merged sequences were converted to FASTA format using seqtk version 1.4-r122[26]. Read numbers at each processing step are provided in Table S2.

Primer coverage was evaluated using a custom Python script incorporating Biopython[27, 28]. Primer sequences were provided as a tab-delimited text file containing primer identifiers and their corresponding nucleotide sequences, while target sequences were supplied in FASTA format. Both degenerate and non-degenerate primers were supported, with ambiguous nucleotides interpreted according to IUPAC codes. Each primer was mapped against the target sequences in both forward and reverse-complement orientations. The resulting unique matches were summarised to compare the *in-silico* sequence coverage of different primer designs. Based on the coverage, primers for amplification of IGKV1&2 and IGLV1 were optimised by adding degeneracy and previous version of primers were renamed “old”.

### 2.8. Assessment of primer coverage using in-house 5′ RACE sequencing

Total RNA extracted from PBMCs (see section 2.1) isolated from a Scottish Mule female sheep housed at the Moredun Research Institute (UK), was used for 5′ RACE using the SMARTer® RACE 5′/3′ Kit (Takara Bio; 634858), according to the manufacturer’s instructions. One microgram of RNA was used per reaction. IgM, IgD, IgG, IgA, Igλ and Igκ transcripts were amplified with SeqAmp™ DNA Polymerase (Takara Bio; 638504) using the kit’s universal primer mix as the forward primer and an isotype-specific constant region primer as the reverse primer. IgM, IgD, IgG, IgA and Igλ were amplified for 30 cycles with an annealing temperature of 64 °C. IgK was amplified for five cycles at 63 °C followed by 30 cycles at 60 °C. The amplicons were purified using the NucleoSpin Gel and PCR Clean-up Kit (Macherey-Nagel, 740609.10) and sequenced by Genewiz (UK) using 2 × 250 bp Illumina sequencing.

Sequencing reads were examined in Geneious version 2015.1.3 (Dotmatics). Reads originating from the 3′ end of the amplicons were identified by alignment to *Ovis aries* constant-region reference sequences from IMGT and excluded from the forward-primer analysis. The remaining 5′ reads were aligned to *O. aries* variable-region references to locate the primer-binding sites. Sequences represented by at least 50 reads were retained, and IgM, IgG and IgA reads were pooled for the heavy-chain analysis. Primer coverage was calculated using the custom Python script described in Section 2.7, rather than Geneious. This analysis prompted the addition of a degenerate position to the IGLV1 forward primer; the earlier and revised versions are designated IGLV1_F_v1 and IGLV1_F_v2, respectively (Table 2). Primers were subsequently validated using bulk sheep PBMC-derived cDNA, as described in Section 2.9. Sequencing data are available through accession number PRJNA1541664.

**Table 2:**
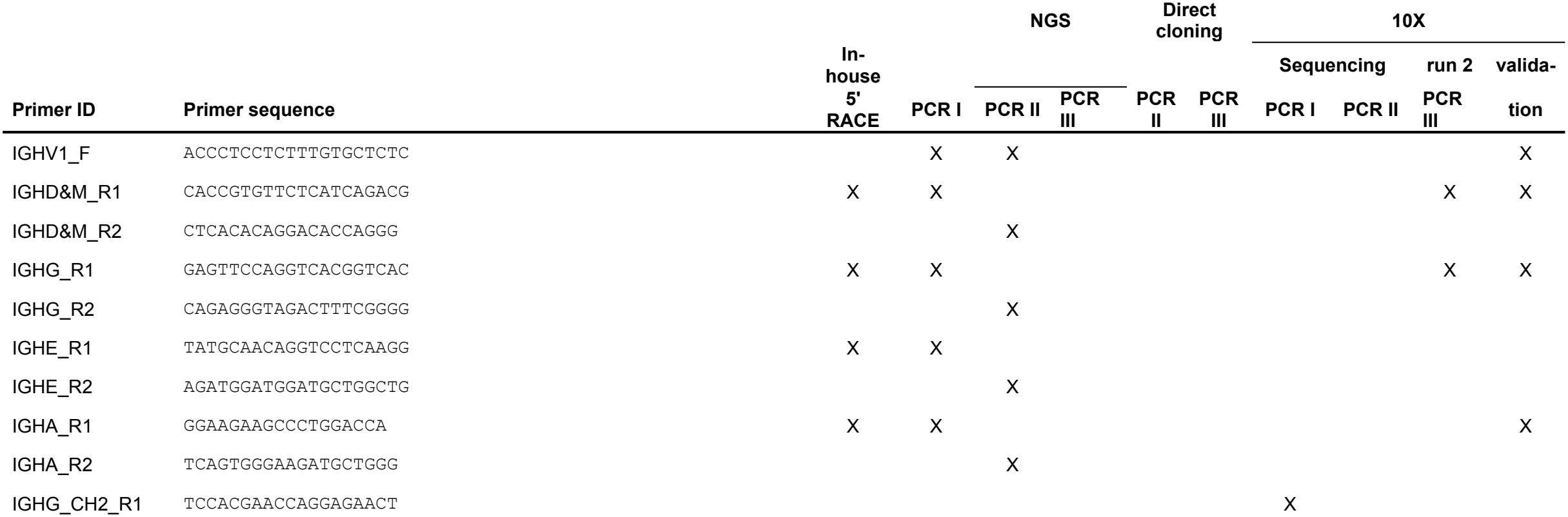
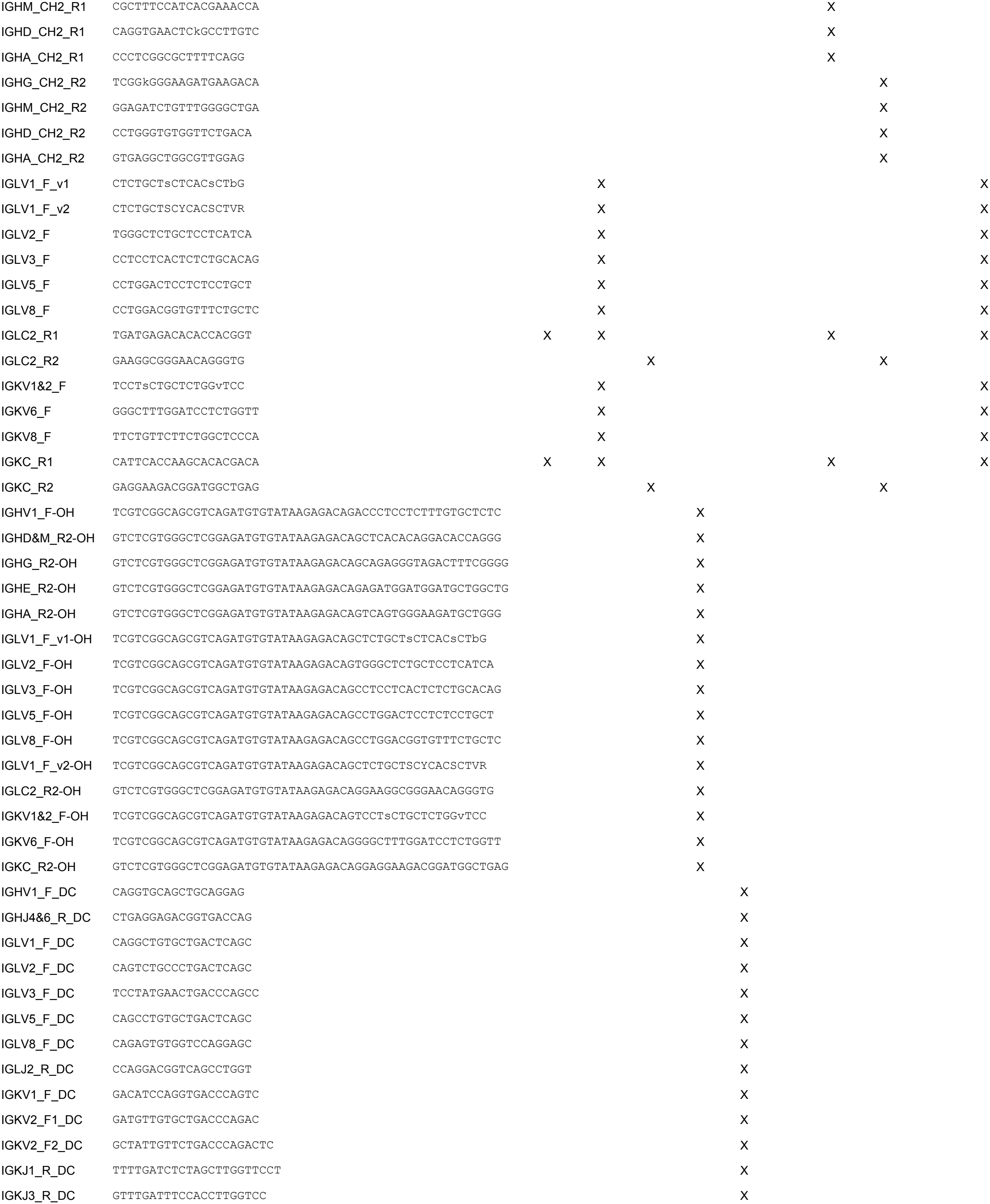
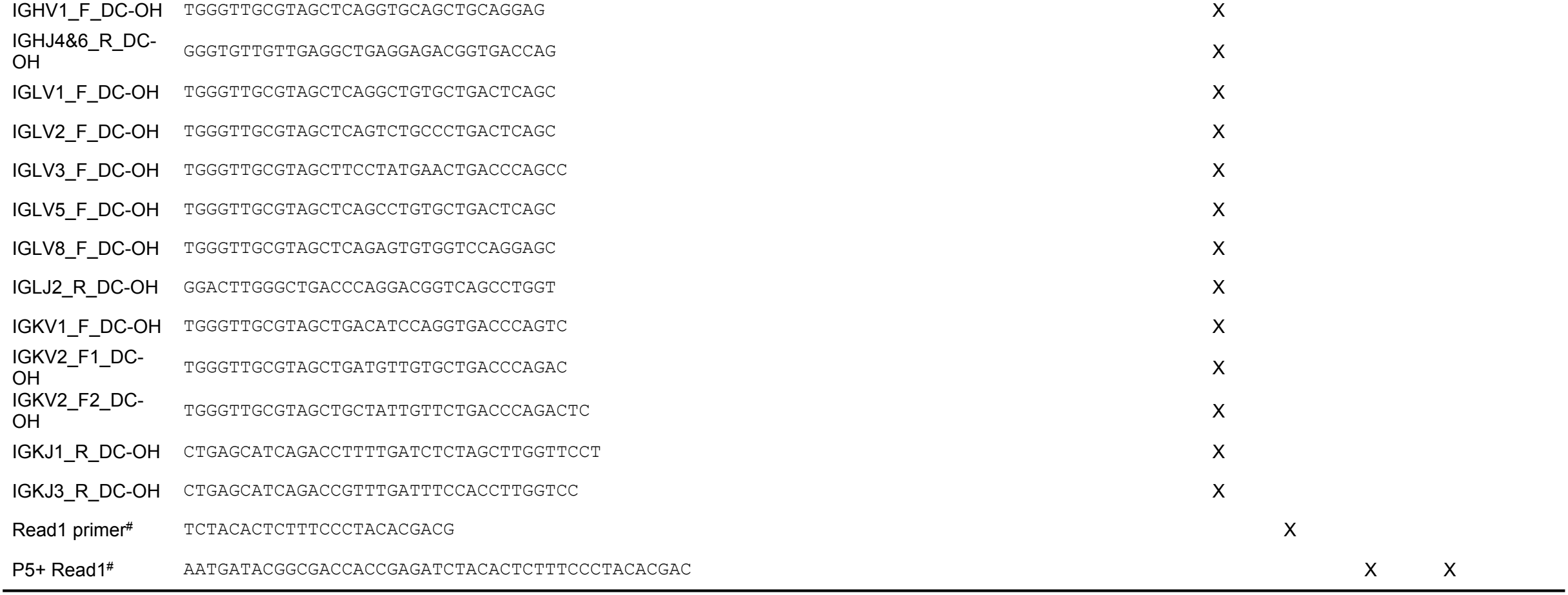
Oligonucleotide primers used for 5′ RACE, immunoglobulin amplification, direct cloning and 10x Chromium V(D)J sequencing.

### 2.9. PCR assessment of primers using bulk sheep PBMCS cDNA

Total RNA was extracted from cryopreserved PBMCs obtained from cross-breed sheep housed at APHA using the RNeasy kit (QIAGEN; 74104), following the manufacturer’s instructions. For each sample, 500 ng of RNA was reverse transcribed with random hexamers (Invitrogen; 100026484) and SuperScript™ IV Reverse Transcriptase (Invitrogen; 18090010). cDNA integrity was assessed by PCR amplification of ATP1A1 and SDHA, using primers described by[30].

Primers for the immunoglobulin heavy, λ and κ chains were assessed by semi-nested PCR. The forward primer was retained between PCR rounds, while PCR II used a nested constant region reverse primer. Primer sets were first tested individually to ensure individual primer efficiency. Equimolar PCR I primer mixes were then prepared for the heavy-chain isotypes IgM, IgD, IgG, IgA and IgE; the λ variable gene groups IGLV1 IGLV3, IGLV5 and IGLV8; and the κ variable gene subgroups IGKV1 IGKV2, IGKV6 and IGKV8. Products generated with each PCR I mix were used as templates in PCR II to test the corresponding nested primers individually.

For PCR I, cDNA was amplified with leader sequence and constant region primers prepared as 10 µM stocks (final concentration 0.05 µM) using Q5 Hot Start High-Fidelity DNA Polymerase (New England Biolabs; M0493). The programme comprised five cycles of 98 °C for 10 s, 63 °C for 15 s and 72 °C for 20 s, followed by ten cycles of 98 °C for 10 s, 58 °C for 15 s and 72 °C for 20 s. PCR I products were diluted 1:20 for PCR II. Using the same polymerase, PCR II was performed for 25 cycles of 98 °C for 10 s, 58 °C for 15 s and 72 °C for 20 s. Primer sequences and reaction volumes are given in Table 2.

### 2.10. Single-cell immunoglobulin amplification and indexing

Reverse transcription was directly performed in the sorting plates using the SensiScript RT Kit (QIAGEN; 205213). For each well, 10 µL of RT master mix was added to the 10 µL containing a sorted single cell, and plates were incubated at 37 °C for 1 h. A reaction containing 50 ng of sheep PBMCs RNA served as a positive control. RT master mix with nuclease-free water was included as a negative control.

Heavy-, κ- and λ-chain transcripts were amplified in separate reactions. PCR I amplified the V(D)J region and part of the constant region from single-cell cDNA. PCR II used a nested reverse primer near the start of the constant region. PCR III added adaptor sequences, followed by a fourth PCR to incorporate Illumina sample indexes. The primers used at each stage are listed in Table 2.

For PCR I, 4 µL of cDNA was added to 21 µL of PCR master mix using Q5 Hot Start High-Fidelity (New England Biolabs; M0493L) composed of; 5 µL of 5× Q5 reaction buffer, 5 µL of 5× Q5 High GC Enhancer, 1 µL of 10 mM dNTPs, 0.5 µL each of 10 µM forward and reverse primer mixes, 0.2 µL of DNA Polymerase, and nuclease-free water. The programme comprised 30 cycles (λ- and κ-) or 25 cycles (IgG and IgM) of 98 °C for 10 s, 54 °C for 15 s and 72°C for 20 s.

For PCR II, PCR I products were diluted 1:20 in nuclease-free water. Two microlitres of diluted product was added to 23 µL of PCR master mix (composition as above). PCR II was performed for IgM, κ- and λ-chain but not IgG. The programme comprised 25 cycles (IgM) or 20 cycles (λ- and κ-) of 98°C for 10 s, 58°C (IgM) or 54°C (λ- and κ-) for 15 s and 72°C for 20 s.

PCR II products (or PCR I for IgG) were likewise diluted 1:20 before PCR III, for which 2 µL of diluted product was added to 23 µL of master mix (composition as above). For κ- and λ-chain amplification, the PCR III primers were used at 40 nM in the master mix. The programme for heavy chains comprised 5 cycles of 98°C for 10 s, 58°C for 15 s, 72°C for 20 s followed by 25 cycles of 98°C for 10 s, 63°C for 15 s, 72°C for 20 s. The programme for λ chains comprised 5 cycles of 98°C for 10 s, 56°C for 15 s, 72°C for 20 s followed by 20 cycles of 98°C for 10 s, 70°C for 15 s, 72°C for 20 s. The programme for κ chains comprised 5 cycles of 98°C for 10 s, 54°C for 15 s, 72°C for 20 s followed by 25 cycles of 98°C for 10 s, 70°C for 15 s, 72°C for 20 s.

Amplification products from PCR I, PCR II and PCR III were examined on a 2% agarose gel. The expected product size at this stage was approximately 500 bp.

### 2.11. Amplification of single-cell antibody variable regions for direct cloning

Single-cell cDNA and PCR I products were generated from Scottish mule female sheep as described above. For the direct cloning workflow, PCR II used primers designed to amplify the variable region from the first codon of framework region 1 to the end of the J gene segment (Table 2).

PCR I products were diluted 1:20 in nuclease-free water, and 2 µL was added to 23 µL of PCR II master mix. Each reaction contained 5 µL of 5× Q5 reaction buffer, 5 µL of 5× Q5 High GC Enhancer, 1 µL of 10 mM dNTPs, 0.5 µL each of 10 µM forward and reverse primer mixes, 0.2 µL of Q5 Hot Start High-Fidelity DNA Polymerase (New England Biolabs), and nuclease-free water to a final reaction volume of 25 µL.

PCR II products were diluted 1:20, and 2 µL was used in a 25 µL PCR III reaction. The PCR III primers added sequences complementary to the ends of the linearised pNeoSec heavy- and light-chain expression vectors. Products were examined on a 1% agarose gel run at 100 V for 45 min; the expected amplicon size was approximately 450 bp.

### 2.12. Direct cloning and recombinant expression of sheep antibodies

The variable heavy chain (VH) and variable light (VL) amplicons of 3 random heavy-light pairs were recombinantly expressed as sheep IgG1 with corresponding κ or λ light-chain as described previously[1]. Briefly the PCR amplified VH and VL carrying extensions for infusion cloning were cloned into pNeoSec vectors in-frame to the downstream sheep IgHG1 (accession no: X69797) and corresponding Igκ (accession no: AY734683.1) or Igλ (accession no: XM_042234149.1) constants regions respectively. The cloning was performed using in-fusion ClonExpress II One Step Cloning Kit (Vazyme; GBP333) with slight modification to manufacturer’s instructions whereby a fourfold volume of unpurified PCR product relative to the molar quantity of vector was used in the recombination reaction.

Two microlitres of each reaction was transformed into Stellar competent cells (Takara; 636767). Cells were plated on SOC agar containing kanamycin (100 µg/mL), then incubated overnight at 37 °C. Five colonies of each transformation for the selected clones were miniprepped using the Monarch Spin Plasmid miniprep kit (New England Biolabs; T1110L) following the extended manufacturers protocol and transiently co-expressed as IgG1 and Igκ or Igλ pairs. Briefly, 0.8 × 10⁶ cells/mL of Expi293^FTM^ were seeded into 5 mL of Expi293 Expression Medium (Gibco; A1435101) in 50 mL mini bioreactors (Corning; 431720) a day before transfection. The following day, 2.5 μg of the plasmid DNA constructs for both the heavy and the light chain plasmids were mixed in 500 µL of Opti-MEM (Gibco; 31985062) containing 25 μL of polyethylenimine (PEI) 40K MAX (1mg/mL; Polysciences; 24765) and added to the cells. After 16 hrs following transfection, 85 µL of valproic acid (0.76 mg/mL), 35 µL of sodium propionate (0.61 mg/mL), and 90 µL of sterile-filtered 45% (w/v) D-glucose solution were added to the transfected cultures which were then incubated for further 3 days before harvesting culture supernatants containing antibodies. The expression of antibodies was assessed by SDS-PAGE usingNuPAGE™ 4-12% Bis-Tris gels (Thermo Fisher Scientific; NP032) and western blot under reducing and non-reducing conditions to confirm expected size and chain composition. The western blot was probed using, HRP-conjugated donkey anti-sheep/goat IgG at 1:2,500 dilution (Bio-Rad; STAR88P) with ECL Prime Reagent substrate (Cytiva; RPN2236).

### 2.13. High-throughput single-cell antibody sequencing

CD40⁺ cells sorted as described in section 2.5, were centrifuged at 400 × g for 10 min at 22°C and counted using a Countess™ 3 (Invitrogen). Approximately 20,000 cells were loaded into each of two replicate reactions using the Chromium GEM Single Cell 5′ Kit v3 (10x Genomics; PN-1000695). GEM generation, reverse transcription and cDNA amplification followed the manufacturer’s instructions. The V(D)J enrichment procedure was adapted from our cattle antibody sequencing workflow[14]. Extended sheep-specific constant region primers (Table 2) were used in place of the human and mouse primers supplied for V(D)J amplification. The remaining library preparation steps followed the 10x Genomics protocol. The fragmented V(D)J libraries were indexed using the Dual Index kit TT Set A (10X Genomics; PN-1000215) and sequenced on an Illumina NextSeq 2000 as recommended by 10x Genomics. Following the first sequencing run, heavy-chain amplification was repeated separately for IgG and IgM from each of the two post-V(D)J enrichment Chromium reactions. Each PCR used 8µL of step 3.4 output as template, with 1µL of 10µM forward primer and 3µL (10µM) of the corresponding sheep-specific IgG or IgM reverse primer (Table 2), using the same cycling conditions as the manufacturer’s enrichment method increased to 12 cycles. The four resulting products (IgG and IgM from each reaction) were fragmented and indexed separately using the Dual Index Kit TT Set A (10X Genomics; PN-1000215), then sequenced in a second run on an Illumina NextSeq 2000.

A custom sheep V(D)J reference containing curated *IGH*, *IGK* and *IGL* gene segments was generated using cellranger mkvdjref (Cell Ranger version 10.1). FASTQ files from each library were processed separately with cellranger vdj using this reference. In addition to the Cell Ranger V(D)J analysis, antibody amino acid sequences were annotated using IgMAT[31], a n in-house-developed tool, with hidden Markov models built from IMGT sheep sequences [32] to identify framework and complementarity-determining regions. For sequencing runs 1 and 2 combination, productive IGH, IGK and IGL contigs were extracted from the Cell Ranger filtered_contig_annotations.csv files with their cell barcodes, variable-region sequences and constant-region annotations. Within each 10x reaction, libraries were merged by barcode, and duplicate chains with the same chain identity, variable-region nucleotide sequence and constant-region annotation were counted once. We first combined the separate IgG and IgM libraries from sequencing 2, then integrated these with sequencing 1. Each unique barcode was classified as containing exactly one productive heavy and one productive light chain (1H1L), a heavy chain only (1H0L), a light chain only (0H1L), or multiple heavy or light chains (>1H >1L). Heavy chains that were not assigned to an IgG, IgM or IgA were classified as “ambiguous H”. Library-level and merged barcode counts were compared at each stage to show how many cells gained a paired chain without counting the same barcode twice.

### 2.14. Validation of V(D)J amplification by nested PCR

Following amplification of the 10x Genomics cDNA with the universal 10x Genomics forward primer and the multiplexed pool of sheep constant-region reverse primers, the products were tested independently by each chain-specific nested PCR to ensure all chains were present in the multiplex amplicon. For each reaction, 10 ng of the 10x GEM V(D)J product was amplified with Q5 Hot Start High-Fidelity DNA Polymerase (New England Biolabs; M0493). The forward primers targeted sheep variable gene segments and the reverse primers bound within the constant region, upstream of the reverse primers used for the initial 10x GEM amplification (see Table 2). Both primer binding sites were therefore internal to the first amplicon. Separate reactions were performed for IgG, IgM, IgA, Igλ and Igκ for 30 cycles, with an annealing temperature of 54°C for Igλ and 58°C for all other targets. Products were assessed by 1.5% agarose gel electrophoresis as described above. 10x Genomics data are available through accession number PRJNA1541664.

## 3. Results

### 3.1. A panel of antibodies identifies overlapping sheep B cell populations

Using thawed, cryopreserved sheep PBMCs, we evaluated antibodies against putative B cell markers, including antibodies originally developed for B cell labelling in other species and selected those that gave the most distinguishable populations for the final panel (Table 1; Table S1). CD40, IgL, CD79α and Pax5 labelled broadly overlapping populations in the three sheep examined (Fig 2). Sheep 1 and 2 were Scottish mule sheep from Moredun and sheep 3 was a crossbreed from APHA. CD40 labelled the largest of these populations in all animals, accounting for 37.5-73.7 % of the lymphocytes retained for analysis, also showing variability across animals. The corresponding ranges were 25.0-57.6 % for IgL and 41.9-71.0 % for CD79α⁺Pax5⁺ cells.

**Fig 2.**
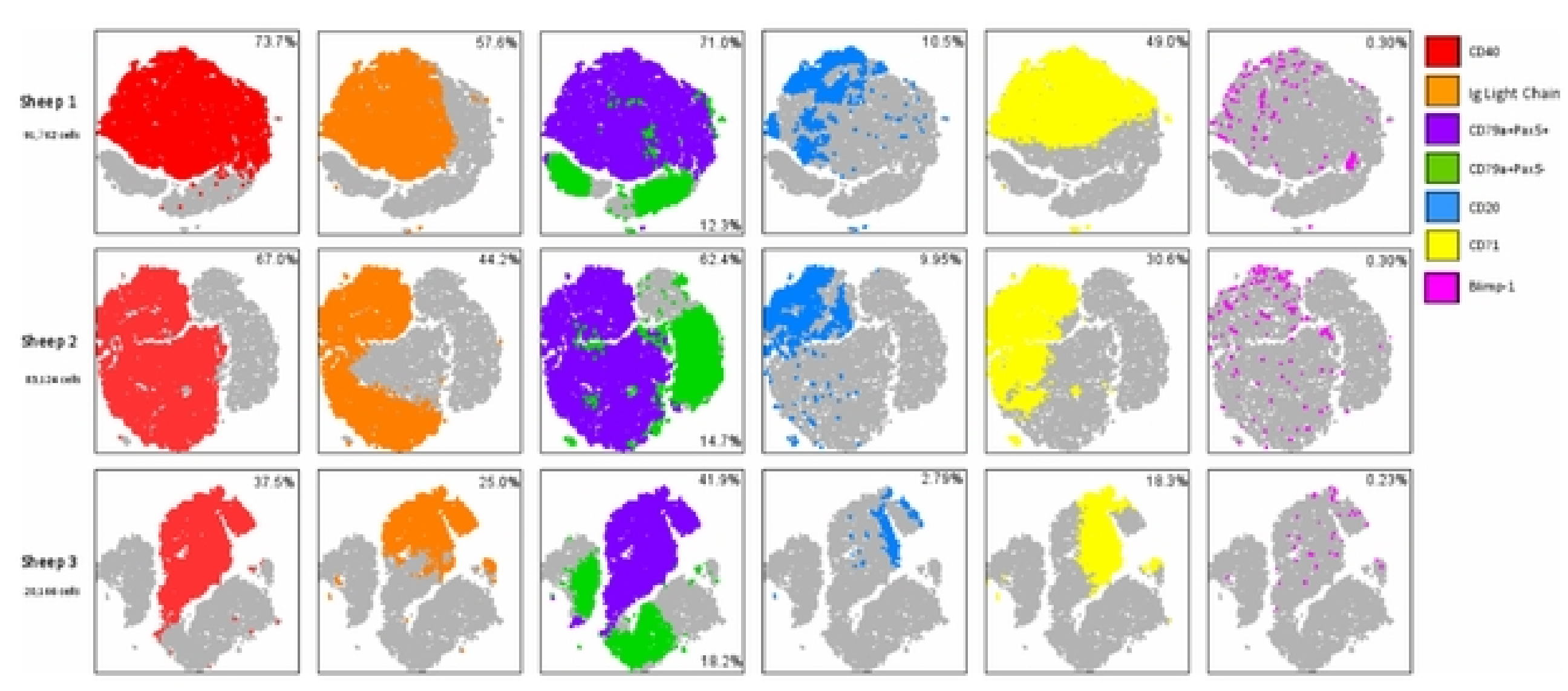
Distribution of B cell markers in sheep PBMCs by t-SNE. Lymphocytes from three sheep were separately analysed by flow cytometry after exclusion of dead cells and CD4⁺, CD8⁺ and CD14⁺ events. For each sheep, the same t-SNE map is shown with CD40, Ig light chain, CD79α and Pax5, CD20, CD71, or Blimp-1-positive cells overlaid in colour; other cells are shown in grey. The percentages indicate the frequency of each positive population among the cells plotted. For CD79α and Pax5, the upper value refers to CD79α⁺Pax5⁺ cells and the lower value to CD79α⁺Pax5⁻ cells.

The t-SNE overlays showed a similar arrangement of marker-positive populations in all three animals, although sheep 3 contributed fewer events (Fig 2). This animal had a higher proportion of cells excluded by the viability, CD4, CD8 and CD14 gates than sheep 1 or 2 (Fig S1B). The marker-positive populations did not overlap completely. In particular, some CD40⁺CD79α⁺Pax5⁺ cells were IgL⁻, and a CD79α⁺Pax5⁻ population was also visible as observed in cattle[13]. These populations cannot be assigned to a B cell differentiation state from the present panel alone.

We also tested antibodies against CD20 (marker of mature B cells), CD71 (marker of cell activation and proliferation) and Blimp-1(transcription factor driving B cell differentiation into antibody-secreting cells) used in other species to see whether they stained cells within the putative sheep B cell population[12, 13]. CD20 and CD71 labelled subsets overlapping the CD40⁺ and CD79α⁺Pax5⁺ populations, although their frequencies varied between animals (Fig 2). Blimp-1⁺ events were rare, representing approximately 0.3% of the analysed cells in each sheep. Most were CD79α⁺ but retained strong Pax5 staining (Fig S2). This Pax5-high profile was unexpected for fully differentiated antibody-secreting cells. The overlaps suggest that CD20 and CD71 stain subsets within the putative B cell population, with frequencies that differ between sheep. However, these data do not establish antibody specificity, the differentiation state of the stained cells, or the cause of the differences between animals.

### 3.2. Exclusion of T cells and monocytes improves the CD40⁺ gate

We next assessed how well the surface gate identified the CD79α⁺Pax5⁺ population and explored non-B cell markers to help visualise B cells[33]. Without exclusion of CD4⁺, CD8⁺ and CD14⁺ cells, the CD40⁺ gate contained a visible CD79α⁻Pax5⁻ fraction (Fig 3). After the CD4⁺, CD8⁺ and CD14⁺ cells were excluded, the proportion of CD40⁺ cells increased from 42.9 % to 78.5 % of the analysed population. Within the CD40⁺ gate, CD79α⁺Pax5⁺ cells increased from 84.7 % to 97.3 %, consequently reducing the CD79α⁻Pax5⁻ fraction.

**Fig 3.**
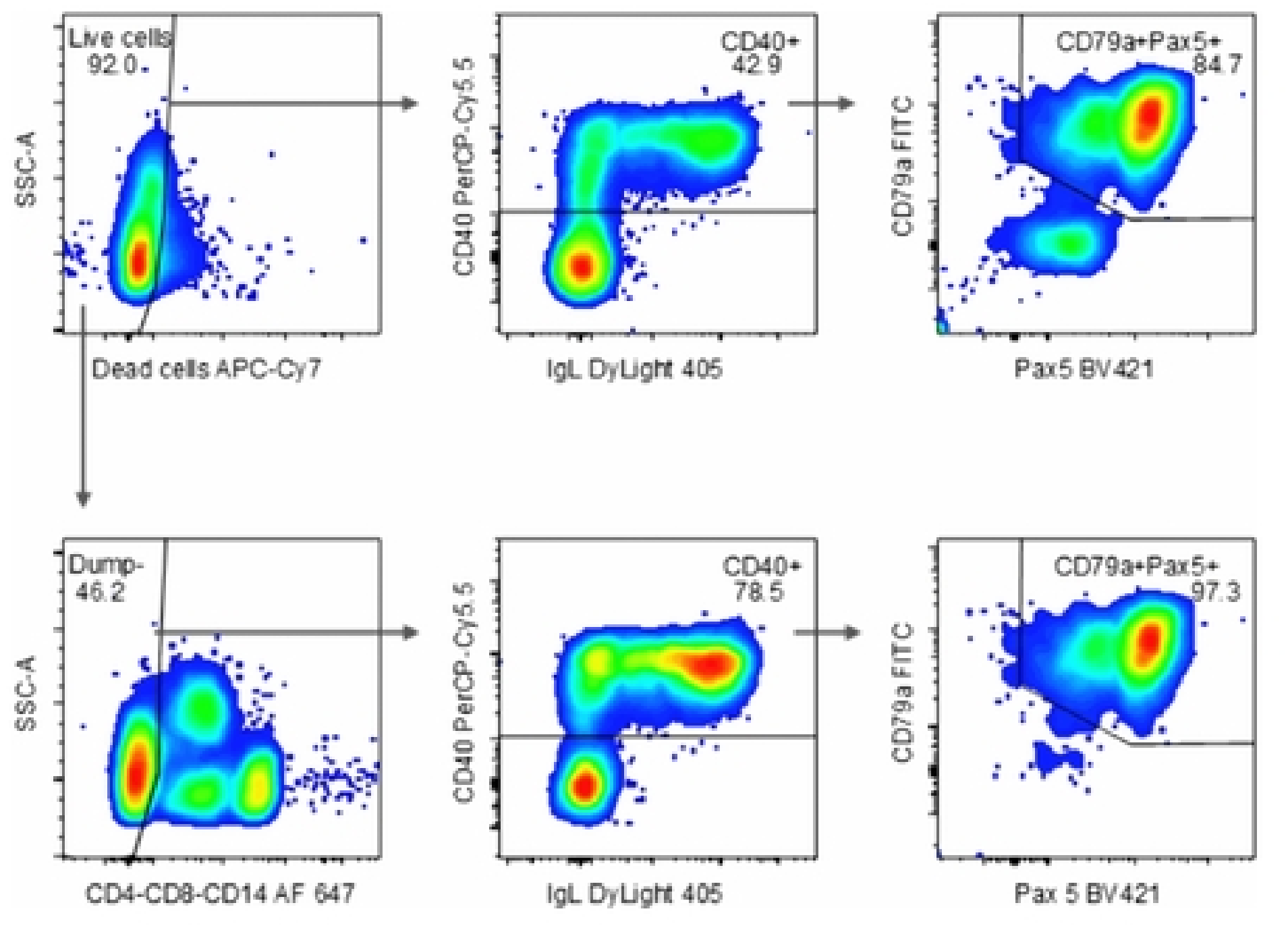
Enrichment of sheep B cells by dump gating and confirmation of CD79α and Pax5 staining. Representative flow cytometry plots show PBMCs gated after exclusion of dead cells alone (top panels) or after exclusion of dead cells and CD4⁺, CD8⁺ and CD14⁺ cells as well (bottom panels). The CD40⁺IgL⁺ population almost doubled following dump gating. Within this population, the proportion staining CD79α⁺Pax5⁺/dim increased from 84.7% to 97.3%. Percentages are relative to the parent gate in each plot. The enrichment of CD79α and Pax5 staining within the CD40⁺IgL⁺ population supports the use of these antibodies to identify sheep B cells.

The reciprocal analysis showed that few CD79α⁺Pax5⁺ cells remained in the CD40⁻ gate, particularly after exclusion of CD4⁺, CD8⁺ and CD14⁺ cells (Fig S3A). The marker overlays also showed that most CD14⁺ and CD8⁺ cells, and all CD4⁺ cells, fell outside the CD40⁺ gate (Fig S3B). These results support the use of CD40 with the exclusion markers (CD4⁺, CD8⁺ and CD14⁺) to enrich sheep B cells for sorting. IgL can be retained in the panel to record light-chain staining on the sorted cells.

### 3.3. Primer design and coverage in a published sheep repertoire

Having established a surface gate for enriching sheep B cells, we next assessed primers for recovering their immunoglobulin chains. The organisation of the sheep light-chain loci has been described previously, and a more recent study annotated the heavy- and light-chain loci in the reference Rambouillet assembly[8, 9]. For this study, we used our annotation of the IGH locus to position the constant-region primers shown in Fig 4. The first-round reverse primers lie further into the constant region, while the nested primers are closer to the V(D)J region. The resulting primer set targets the heavy-chain isotypes and the λ and κ light chains (Table 2).

**Fig 4.**
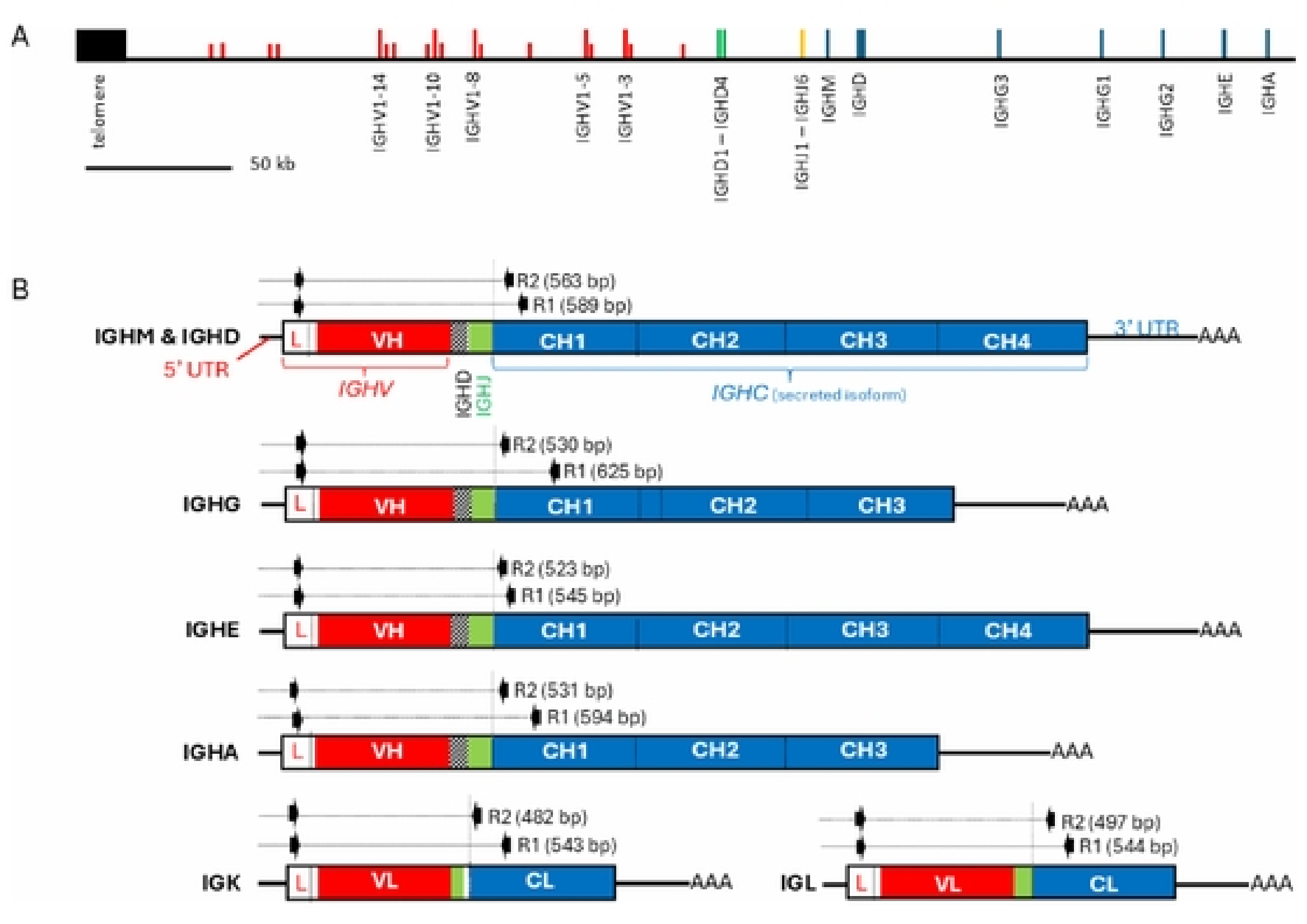
Annotation of the sheep *IGH* locus and placement of immunoglobulin amplification primers. (A) Manual annotation of the *IGH* locus in the Rambouillet sheep genome assembly (ARS-UI_Ramb_v2.0; chromosome 18: 67,574,000–67,984,460). (B) Schematic showing representative positions of the first-round reverse primers (R1; PCR I) and nested reverse primers (R2; PCR II and PCR III) for heavy- and light-chain amplification. The predicted amplicon length is indicated for each primer pair. R1 primers extend further into the constant region to allow isotype and subclass identification, whereas R2 primers bind closer to the variable region to retain more variable-region sequence. Predicted amplicon lengths range from 482 to 625 bp and were selected for Illumina paired-end sequencing.

We first assessed primer coverage against a published 5′ RACE repertoire [10] from four healthy male Suffolk-cross sheep aged 1.5 to 6 years old (BioProject PRJNA900592; Table 3; Table S2), allowing us to assess unbiased V gene segment coverage. The IGHV1 forward primer matched 91.29 % of heavy-chain sequences. The nested IGHG reverse primer matched 97.54 %. Frequencies of light-chain reads differed between V gene groups expectedly due to gene usage frequency. This was particularly clear for λ chains, where the IGLV1 primer accounted for most matches in the published dataset.

**Table 3:** In silico coverage of ovine immunoglobulin primers against published 5′-RACE repertoire sequences^#^.

| **Primer-Name** | **% of coverage (number of reads)** |
|---|---|
| **IGHG** |  |
| Oaries_IGHG_R2 | 97.54 (5500397) |
| Oaries_IGHV1_F | 91.29 (5148347) |
| **IGK** |  |
| Oaries_IGKC_R2 | 96.55 (6196304) |
| Oaries_IGKV6_F | 0.006 (404) |
| Oaries_IGKV8_F | 2.41 (154392) |
| Oaries_IGKV1&2_F_old | 34.94 (2242532) |
| Oaries_IGKV1&2_F | 92.35 (5927186) |
| all KV combinations (with KV1&2_F) | 94.77 |
| **IGL** |  |
| Oaries_IGLV2_F | 11.24 (723907) |
| Oaries_IGLV3_F | 12.03 (774459) |
| Oaries_IGLV5_F | 0.02 (1370) |
| Oaries_IGLV8_F | 0 (0) |
| Oaries_IGLV1_F_old | 6.86 (441444) |
| Oaries_IGLV1_F_v1 | 68.03 (4380309) |
| Oaries_IGLV1_F_v2 | 69.64 (4484491) |
| all LV combinations (with LV1_F_v1 new) | 93.14 |

<sup>#</sup>Primer coverage was assessed using publicly available IGHG, IGK and IGL sequencing data from four sheep[10]; BioProject PRJNA900592.

Sequence variation at the forward-primer binding sites led us to revise several primers, including the introduction of degenerate bases at selected positions. The revised IGKV1&2 primer increased coverage from 34.94 % to 92.35 %. For IGLV1, the initial primer matched 6.86 % of sequences; and 68.03 % with a revised primer (Iglv1_F_v1) designed after optimisation (Table 3). Coverage of the revised set therefore increased, although coverage remained dependent on the V genes represented in the animals used for this dataset. The constant region primers IGHG_R1, IGKC_R1, IGLC2_R1 and IGLC2_R1 were located beyond the sequence covered in Park et al. and their coverage could not be assessed.

### 3.4. Assessment of forward primers using in-house 5′ RACE sequences

We next assessed the forward primers against an independent 5′ RACE dataset generated as part of this study (Table 4). IgM, IgG and IgA sequences were pooled for this analysis. Among the heavy-chain sequences, IGHV1_F matched 82.07 %.

**Table 4:** Coverage of immunoglobulin forward primers in sheep 5′-RACE sequencing data^#^.

| **Primer-Name** | **% of coverage (number of reads)** |
|---|---|
| **IGHG** |  |
| IGHV1_F | 82.07 (99800) |
| **IGK** |  |
| IGKV1&2_F_old | 56.28 (6324) |
| IGKV1&2_F | 81.87 (9199) |
| IGKV6_F | 0 |
| IGKV8_F | 0.57 (64) |
| all IGKV combinations (with KV1&2_F) | 82.44 (9263) |
| **IGL** |  |
| IGLV1_F_old | 16.57 (8827) |
| IGLV1_F_v1 | 63.76 (33965) |
| IGLV1_F_v2 | 66.28 (35307) |
| IGLV2_F | 14.35 (7645) |
| IGLV3_F | 4.37 (2326) |
| IGLV5_F | 0.05 (25) |
| IGLV8_F | 0 |
| all IGLV combinations (with IGLV1_F_v2) | 85.05 (45303) |

<sup>#</sup> IGLV8 and IGKV6 have no eligible sequences after the ≥50-read filter. Their coverage is therefore not assessable (N/A)

In the κ dataset, IGKV1&2_F matched 81.87 % of retained sequences (Fig S4). IGKV8 was represented by 64 retained sequences only. IGLV1 was the most represented λ V gene group, followed by IGLV2 and IGLV3. The IGLV1 was optimised by adding one degeneracy nucleotide, increasing coverage of in-house 5’ reads from 63.76 % to 66.28 %. Of note, the newly designed primer, IGLV1_F_v2, covered 74.24 % of IGL reads from the published dataset [10] (Table 3). Coverage was 14.35% for IGLV2 and 4.37 % for IGLV3; all four primers reached 85.05 % coverage of all IgL reads.

Few IGLV5 sequences and no IGLV8 or IGKV6 sequences were available in this dataset, so their primer coverage could not be assessed in the same way. Overall, the independent 5′ RACE data support high coverage of the V gene groups well represented in the sampled repertoire.

### 3.5. Validation of immunoglobulin primers on sheep PBMC cDNA

The sequence analyses indicated that the primers covered the main V gene groups observed in sheep. We next examined whether they produced the expected PCR products from PBMC cDNA (Fig 5). In singleplex PCR reactions, the shared heavy-chain forward primer amplified products with each of the IgG, IgM, IgA and IgE reverse primers (Fig 5A). The IGLV1, IGLV2, IGLV3 and IGLV5 primers also produced products, whereas IGLV8 amplified poorly. For κ chains, amplification was strongest with IGKV1&2; IGKV8 gave a weak product and IGKV6 gave no detectable product.

**Fig 5.**
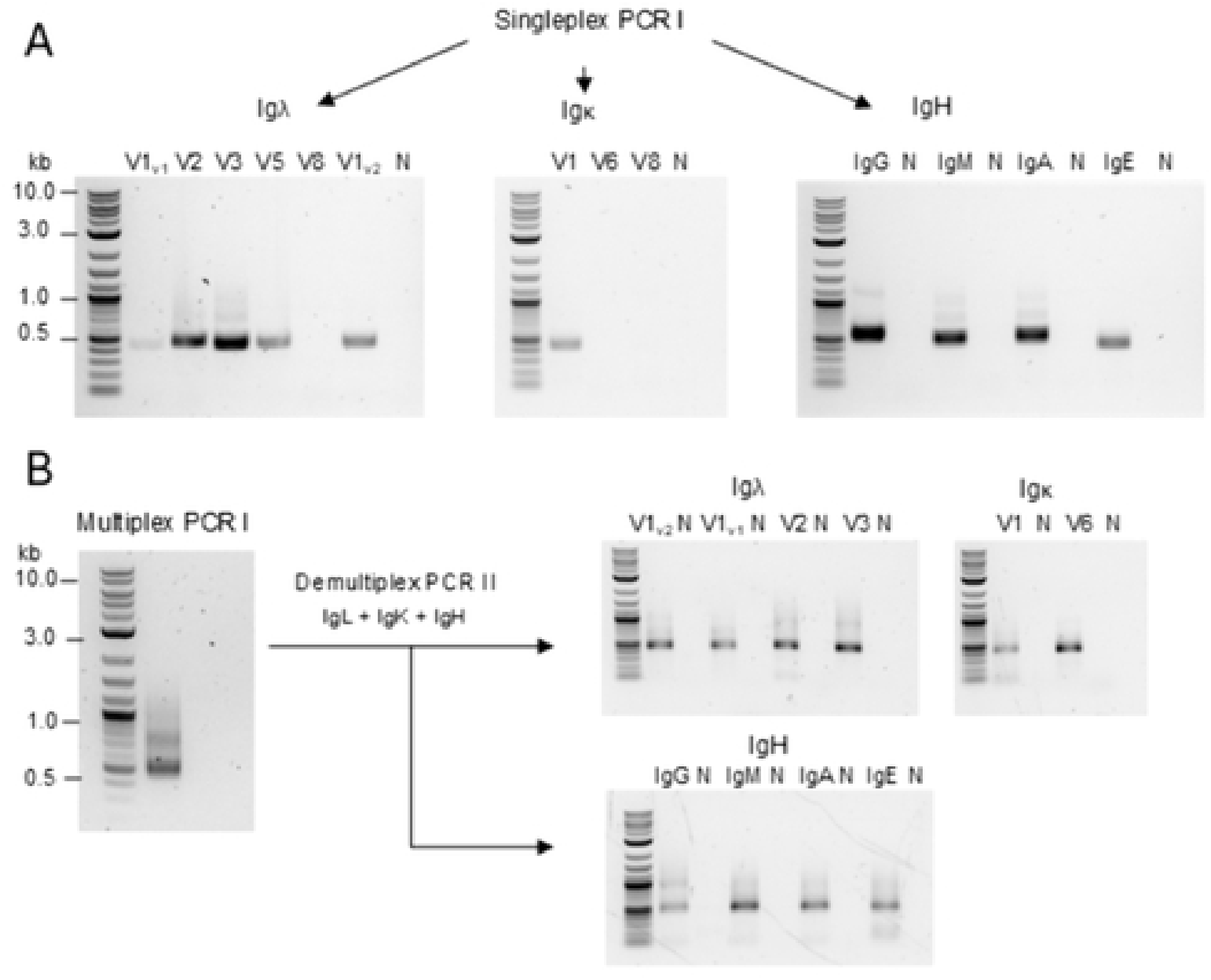
Singleplex and multiplex validation of primers targeting expressed sheep immunoglobulin genes. (A) Singleplex PCR I using sheep PBMC cDNA. Each Igλ and Igκ V-region forward primer was tested with its corresponding constant-region reverse primer. The shared IgH forward primer was tested separately with IgG, IgM, IgA and IgE constant-region reverse primers. (B) Heavy- and light-chain primers were pooled for PCR I. The multiplex product was then used as template for separate, semi-nested PCR II reactions with the indicated primer pairs. N, negative control. Molecular-weight ladder sizes are shown in kilobases. (C-D) Recovery of sheep immunoglobulin heavy and light chains from sorted single cells. (C) Representative PCR II gels showing IgG and IgM heavy-chain amplification from individual cells. In this representative example 8 cells yielded an IgG product, with one further faint band, whilst the other 4 cells yielded an IgM product, all cells were Igλ positive.

We then tested whether pooling the primers in the first PCR affected recovery of individual targets. Separate nested reactions from the multiplex product recovered the heavy-chain isotypes and the main λ and κ V gene groups shown in Fig 5B. Thus, these targets could still be amplified after a shared first-round reaction.

The weak or absent products for IGLV8 and IGKV6 are consistent with the lack of corresponding reads in our 5′ RACE dataset. IGKV8 was detected by 5′ RACE, despite its weak PCR product here. Taken together, the sequence and cDNA data suggest that the primers can amplify the major expressed immunoglobulin groups represented in the repertoires examined, both individually and in multiplex. Coverage of rare genes or alleles not represented in these datasets remains uncertain, and these experiments do not show whether all targets amplify with equal efficiency.

### 3.6. Recovery of heavy- and light-chain products from single sheep B cells

Having confirmed amplification from PBMC cDNA, we tested the primers on individually sorted CD40⁺ cells (Fig S5). A Paired heavy and light-chain pairs were detected in 30 of the 80 wells (37.5%). Of these eighteen wells yielded an IgG product only, eight yielded an IgM product only, and two yielded both IgG and IgM products. Wells positive for both isotypes were also seen in separate optimisation experiments. All light chains detected were Igλ, while no Igκ was amplified in this experiment. Overall, heavy- and light-chain PCR products were recovered together from 30 of 80 wells (37.5%). This is comparable to a cattle single-cell PCR workflow in which both products were obtained from 26 of 84 wells (31.0%)[14]. These figures describe co-amplification within a well, rather than sequence-confirmed pairs. Sequencing is still needed to determine whether the two sheep wells with both IgG and IgM products contain a single assignable heavy-light pair.

### 3.7. Recombinant expression of antibodies recovered from single cells

Three heavy-light chain combinations were selected for recombinant expression, hereafter referred to as D10 with a κ light chain, and A11 and A12 with λ light chains. Five clones were screened for each antibody. SDS-PAGE and western blotting showed bands at the expected molecular sizes for all three antibodies under reducing and non-reducing conditions (Fig S6). Three clones of each antibody were also submitted for Sanger sequencing. Heavy- and light-chain sequences were obtained for D10 and A12. For A11, the heavy-chain sequence was obtained, but the light-chain reads were of insufficient quality to confirm its sequence.

### 3.8. Paired-chain recovery by 10x Genomics single-cell sequencing

Two 10x Genomics reactions were prepared from CD40⁺ cells from the same sheep. Chain-specific nested PCR detected IgG, IgM, IgA, Igλ and Igκ products from the multiplex-amplified 10x material (Fig S7). Cell Ranger estimated 12,420 and 14,072 cells in the two reactions (Supplementary Table 4, sequencing 1). One heavy and one light chain (1H1L) were recovered from 1,798 cells in replicate 1 and 2,112 cells in replicate 2, corresponding to respectively 14.48% and 15.01% of the estimated cells. Most cells with a recovered chain had a light chain but no heavy chain (>84% in each replicate). We therefore re-amplified and re-sequenced the IgG and IgM heavy chains separately (R1-G, R1-M, R2-G and R2-M; Supplementary Table 4, sequencing 2).

Following repeat heavy-chain enrichment and pooling of reads form the two sequencing runs, approximately 65% of cells with at least one recovered immunoglobulin chain had exactly one heavy and one light chain in each replicate (Fig 6A), showing that heavy-chain re-sequencing had a substantial effect on the number of pairs recovered.

**Figure 6.**
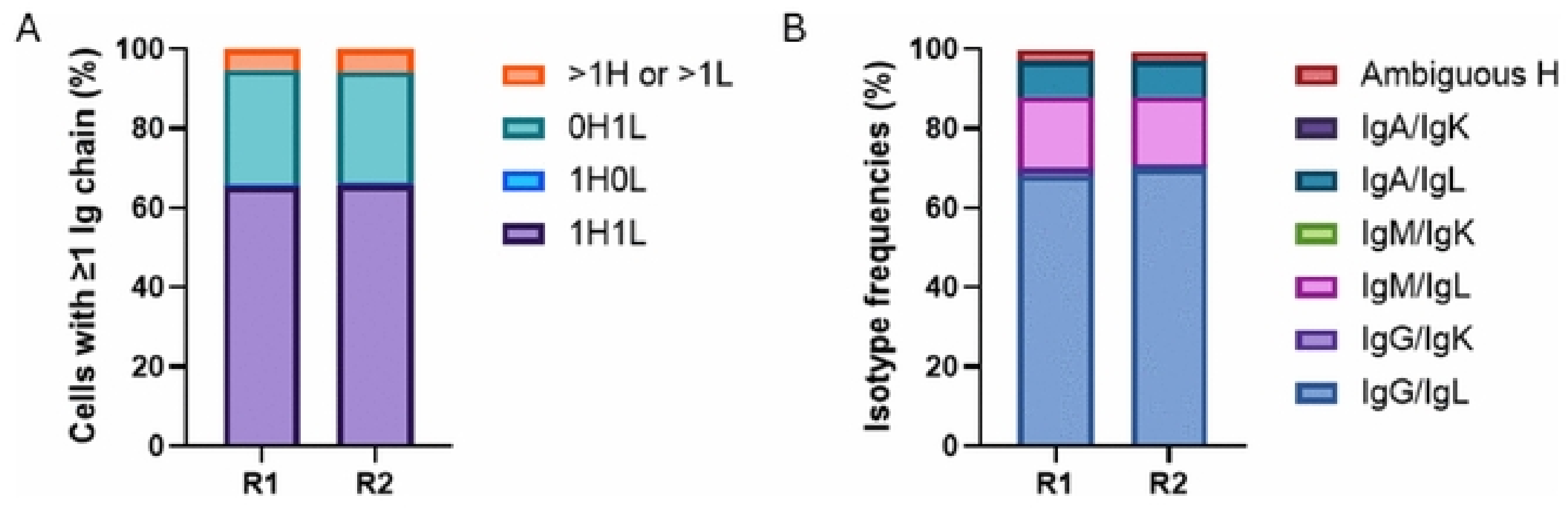
Recovery and isotype distribution of sheep immunoglobulin chains by 10x single-cell sequencing. (A) Cells with at least one recovered productive immunoglobulin chain were classified by the number of heavy (H) and light (L) chains detected. Categories are one heavy and one light chain (1H1L), heavy chain only (1H0L), light chain only (0H1L), or more than one heavy or light chain (>1H or >1L). Percentages are calculated among Cell Ranger-estimated cells, all of which had at least one recovered heavy or light chain. (B) Heavy-chain isotype and paired light-chain type among the 1H1L cells shown in A. “Ambiguous H” denotes cells with one recovered heavy chain for which the isotype could not be assigned unambiguously. IgL and IgK denote λ and κ light chains, respectively. R1 and R2 are separate 10x Genomics reactions from the same sheep.

Among the 1H1L cells, IgG paired with Igλ was the most frequent combination in both replicates (68.16% for replicate 1 and 69.98% for replicate 2), followed by IgM paired with Igλ (Fig. 6B). Smaller proportions had IgA heavy chains or Igκ light chains. A few cells had one heavy and one light chains, but the heavy-chain isotype could not be assigned unambiguously. The distributions were similar between the two reactions.

These results show that paired sheep immunoglobulin chains can be recovered using the adapted 10x workflow.

## 4. Discussion

This study brought together flow cytometry, immunoglobulin primer design and single-cell antibody recovery in sheep. CD40, IgL, CD79α and Pax5 labelled broadly overlapping populations, and exclusion of T cells and monocytes increased the proportion of CD79α⁺Pax5⁺ cells within the CD40⁺ gate. This supports the use of the panel to enrich sheep B cells. The Pax5 antibody used here was clone 1H9, previously shown to cross-react in cattle, whereas earlier staining of sheep lymph-node tissue used clone Dak-Pax5[7, 13]. The primers amplified the main immunoglobulin groups represented in the repertoires examined, and selected products were taken through to recombinant expression. Together, these results establish a route from sheep B cell enrichment to antibody expression, although neither the gate nor the primers can be assumed to capture every B cell or expressed sequence.

For sorting, we recommend excluding dead cells together with CD4⁺, CD8⁺ and CD14⁺ cells before selecting CD40⁺ cells. In the example shown, 97.3% of cells in this CD40⁺ gate co-expressed CD79α and Pax5. IgL can be recorded on individual sorted cells or used to select a narrower population, but we would not require IgL positivity when the aim is broad B cell recovery. Some CD40⁺CD79α⁺Pax5⁺ cells were IgL⁻, and antibodies against sheep light chains have previously failed to recognise all cloned B cells[34]. We cannot tell whether incomplete antibody recognition, differences in surface expression or other factors such as undetectable expression on antibody secreting cells account for the IgL⁻ cells here. A small CD79α⁺Pax5⁺ population also remained outside the CD40⁺ gate. CD40 is therefore an enrichment marker, rather than a marker of all sheep B cells. The intracellular markers helped us assess the surface gate; cells used for antibody sequencing were sorted using surface markers.

The panel was tested on cryopreserved PBMCs, allowing samples collected at different times or sites to be stored and analysed together. This is useful for longitudinal studies and when immediate flow cytometry is not possible. Cryopreservation can alter staining of sheep lymphocyte surface markers[35], so CD21 could be assessed as an additional marker when fresh PBMCs are available. Sheep isotype-specific reagents could also be added to examine IgM⁺ or IgG⁺ B cells; such reagents have previously been used in sheep[6].

CD20 and CD71 stained subsets that overlapped the putative B-cell population, with frequencies that varied between sheep. In other species, CD20 is associated with mature B cells and CD71 is often increased on activated or proliferating cells[12]. These staining patterns may help explore variation within the CD40⁺ population, but the antibodies have not been independently validated in sheep and the stained cells cannot yet be assigned functional identities. Blimp-1⁺ events were rare, and most retained strong Pax5 staining. This differs from the reduced Pax5 expression reported for putative Blimp-1⁺ plasma cells in cattle[13]. Blimp-1 staining alone therefore does not establish that these sheep cells secrete antibody; further markers or a direct secretion assay would be needed.

Published and in-house 5′ RACE sequences helped identify variation at primer-binding sites and improve coverage of the expressed sequences available to us. The primers were initially designed using sheep and goat sequences, and comparison with expressed sheep repertoires was particularly useful for the light chains, for which no single forward primer covered every V-gene group. The cDNA experiments tested amplification directly, but gel bands cannot show whether different genes are recovered equally. Weak or absent amplification of IGLV8 and IGKV6 may reflect low expression in the sheep sampled, primer performance or differences from the reference sequences. It does not establish that these genes are pseudogenes. IGKV8 was detected by 5′ RACE despite its weak cDNA product.

Heavy- and light-chain PCR products were recovered together from 30 of 80 single-cell wells (37.5%). The co-amplification rate was similar to a plate-based cattle workflow in which both products were obtained from 26 of 84 wells (31.0%)[14]. Two wells produced both IgG and IgM products, a pattern also seen in other optimisation experiments. More than one immunoglobulin transcript has been reported in some single-B cell datasets[36], but two products from a well do not establish co-expression by one sheep cell. Sequence comparison and review of the sorting records and controls are needed to exclude the possibility of sorting multiple cells, and before those wells can be assigned an unambiguous heavy-light pair. The predominance of λ products should likewise be interpreted within this selected group of CD40⁺, antigen-specific, heavy-chain-positive cells, rather than as an estimate of light-chain usage across sheep.

Sheep variable regions have previously been used to generate antigen-binding single-chain antibody fragments by phage display[11]. Paired single-cell cloning and recombinant expression have also been established in other species[26, 37]. Here, three selected antibody combinations gave detectable recombinant expression. Complete heavy- and light-chain sequences were confirmed for D10 and A12; the A11 light-chain sequence could not be confirmed because the Sanger reads were of insufficient quality, despite detectable expression. These results show that selected products from the sheep workflow can be expressed as recombinant antibodies.

The initial 10x Genomics analysis recovered one heavy and one light chain from approximately 15% of Cell Ranger-estimated cells, with many cells lacking a recovered heavy chain. After separate IgG and IgM amplification and resequencing, paired-chain recovery rose to approximately 65%, and IgG was readily detected among the pairs. This change indicates that the initial result was strongly affected by heavy-chain recovery, possibly because of more efficient amplification of the light chains in the multiplexed 10X PCRs. We would recommend performing independent PCRs equimolarly pooled prior to sequencing. Both reactions came from the same sheep, so their similarity does not establish that recovery or isotype proportions will be the same in other animals.

The number of sheep examined remains a limitation. The flow panel was assessed in three animals, and although primer-binding sites were compared with genome assemblies from several breeds and with available repertoire sequences, staining and amplification were not systematically tested across breeds. We also have not measured whether differences in immunoglobulin transcript abundance between B cells contributed to single-cell recovery; such differences can affect chain recovery in other species[38]. The gates and amplification rates should therefore be checked when the workflow is applied to other sheep populations or to animals after infection or vaccination.

The ability to recover and express antibodies has uses beyond describing a repertoire. Recombinant monoclonal antibodies can be tested individually for binding and function. In human vaccine research, such antibodies have helped identify protective epitopes and guide antigen design, a key part of reverse vaccinology[39]. Antibodies isolated from vaccinated cattle have likewise identified a cross-serotype neutralising epitope of foot-and-mouth disease virus[1]. The sheep surface panel could be extended by adding a fluorescently labelled antigen to select candidate antigen-binding cells for paired sequencing and recombinant expression[40, 41]. Probe controls would be needed to assess non-specific staining, and specificity would be established by testing the expressed antibodies against unlabelled antigen. This is a future application. The current workflow already provides a way to enrich sheep B cells, examine their marker patterns and recover antibodies from individual cells. It can now be taken into studies of vaccination and infection, with the gates and amplification assessed in those settings and refined as further sheep repertoire data become available.

## Acknowledgments

We thank the Flow Cytometry Science and Technology Platform (STP) at The Pirbright Institute and the Moredun Research Institute for maintaining the equipment and providing technical support, Pirbright Immunological Toolbox STP for recombinant expression of sheep antibodies, and the Sequencing and Bioinformatics STP for 10X sample sequencing and providing access to the high-performance computing cluster. We also thank the Pirbright Home Office team for their support and the animal facilities staff at the Animal and Plant Health Agency (APHA) for their care of the sheep and provision of blood samples. We thank the Bioservices Group at Moredun Research Institute for their help and expertise in caring for the animals used in this project.

## CRediT authorship contribution statement

Conceptualization and funding acquisition: KN, TNMN, CR, JAH and MBDP. Supervision: DM, KN, CR, JAH and MBDP. Methodology and/or investigation: KVH, TT, BM, LG, JCS, YCM, AS, JAH and MBDP. Data curation and/or formal analysis: KVH, TT, BM, LG, JCS, AS, YCM and MBDP. Validation and/or visualization: KVH, TT, BM, LG, JCS, YCM and MBDP. Project administration: KVH, TT and MBDP. Resources: KVH, TT, YCM, TNMN, KN and MBDP. Writing - original draft: KVH, TT, BM, DM, KN and MBDP. All authors reviewed the manuscript.

## Ethics statement

Blood collection at APHA was approved by internal Animal Welfare and Ethical Review Body (approval reference PP2273650-2025-016) and performed under Home Office project licence PP2273650, in accordance with the Animals (Scientific Procedures) Act 1986. Blood collection performed at Moredun Research Institute (MRI) was carried out in accordance with the UK Animals (Scientific Procedures) Act, 1986 under Home Office license PP5031947. No animals were culled as part of this study.

## Data availability

Sequencing data are available through accession number PRJNA1541664. Any additional data or material will be made available upon request. All custom scripts used in this study are available at: https://github.com/bhartimittal2976/Sheep-BCR-Reproducible-Code.

## Supporting Information Captions

**S1_Supplementary Material**

**S1_Raw images**

